# An improved sunflower genome assembly enabled by plant Strand-seq

**DOI:** 10.64898/2026.12.07.771757

**Authors:** Eric Gerardo González Segovia, Xu Zhang, Vincent C.T. Hanlon, Dylan R. Moxley, Cassandra Elphinstone, Rakan Haib, Ji Wang, Yanni Wang, Daniel D. Chan, Sariel Hübner, Peter M. Lansdorp, Loren H. Rieseberg, Marco Todesco

## Abstract

Sunflower (*Helianthus annuus* L.) is one of the world’s main oilseed crops and a classic model system for studies of adaptation, speciation, and domestication. The sunflower genome is large (∼3 Gbp) and complex, with >80% being composed of recently diverged repetitive sequences; this has presented challenges to the generation of truly complete genome assemblies, which are fundamental for both research and breeding efforts in this species. Here, we use a newly developed plant Strand-seq approach, in combination with PacBio HiFi, Oxford Nanopore, and Hi-C data, to generate HA412HOv3, a near-gapless assembly of the reference cultivated sunflower genotype HA412HO. To our knowledge, this represents the first use of Strand-seq to support genome assembly outside animals. Strand-seq provided chromosome-wide, orientation-specific information that complemented long-read sequencing and Hi-C scaffolding, supporting contig placement and the correction of misoriented regions, and validating the structure of the new reference. The resulting assembly substantially improves contiguity, closes thousands of gaps, recovers most telomeric regions, and provides a more complete representation of repetitive and structurally complex regions of the sunflower genome. HA412HOv3 will provide an improved foundation for genetic, genomic, evolutionary, and breeding studies in sunflower, including analyses of structural variation and pangenomic diversity. More broadly, our results demonstrate that plant Strand-seq can provide valuable orthogonal information to improve genome assemblies and detect structural variation in large, repetitive genomes.

## Introduction

Sunflower (*Helianthus annuus* L.) is the third most important oilseed crop worldwide and is also widely cultivated for confectionery uses^1,2^. It was domesticated from wild *H. annuus* by Native Americans in what is now the Eastern U.S., about 4,000 years ago^3^. However, extensive cultivation for oil production and systematic breeding efforts started much later, after sunflower was introduced in Europe in the 16^th^ century and became an important oilseed crop in Russia during the 18^th^ and 19^th^ centuries^1,4^. In addition to its agronomic importance, sunflower has long been a major system for studies of plant evolution, adaptation, hybridization, and domestication. Wild *H. annuus* populations occupy a wide range of habitats across North America, from Northern Mexico to Southern Canada. Together with related *Helianthus* species, they have provided classic examples of ecological divergence, hybrid speciation, and adaptive introgression^5,6^. The extensive genetic and phenotypic diversity found in wild sunflower populations also represents a valuable resource for crop improvement. Wild sunflower relatives have been frequently used as donors of useful traits, such as disease resistance and abiotic stress tolerance, in sunflower breeding^7^, as reflected in the pervasiveness of wild sunflower introgressions in the cultivated sunflower genome^8^. Recent studies have highlighted the presence of extensive variation in chromosome structure in both cultivated and wild sunflowers, including large inversions that contribute to local adaptation, reproductive isolation, and agronomic traits^8–10^.

Several high-quality genome assemblies have been generated for cultivated and wild sunflower^8,11–13^, providing an important foundation for sunflower breeding and genetics research. However, a complete reference assembly is still missing for this species. Complete and accurate reference genome assemblies have become increasingly important to genetic, genomic, and evolutionary studies, as well as for crop and animal improvement – they enable accurate characterization of sequence and structural features (genes, repeats, centromeres, telomeres…) and provide the coordinate systems on which studies on genetic diversity, structural variation, trait mapping, and gene function depend. This is particularly important in sunflower, where structural variants, introgressions, and large repetitive regions play a major role in genome evolution and crop improvement. Despite advances in sequencing technologies and genome assembly software, the sunflower genome remains challenging to assemble; at approximately 3 Gbp, it is comparable in size to the human genome, but it has a much larger proportion of repetitive sequences (>80%). The vast majority of these repetitive sequences are from Long Terminal Repeat (LTR) retrotransposon families that have undergone significant recent expansion, resulting in limited sequence divergence^8,11,14^. Together with a complex history of whole-genome duplications^11^, this has presented a considerable obstacle to the generation of truly complete genome assemblies. Currently, two sunflower reference genome assemblies are broadly used, XRQr2.0-SUNRISE and HA412HOv2. HA412HO is a high-oleic acid cultivar bred by USDA^15^, and its genome has been used extensively as a reference in studies on sunflower genome evolution^8,16^, adaptation^9,17^, stress resistance^18,19^, and improvement^10,20^. However, the HA412HOv2 assembly was generated before the widespread availability of current long-read sequencing approaches; while it provides a useful representation of gene space and broad chromosome structure, it contains thousands of gaps, incomplete telomeric regions, and misoriented sequences^11^. These limitations can affect downstream analyses, especially studies of structural variation, pangenomic diversity, and repetitive regions.

Recent efforts to produce complete or near-complete assemblies of large and repetitive genomes have shown the value of combining multiple approaches that provide complementary information on DNA sequence and chromosome structure^21,22^. Here, we use a combination of long-read sequencing technologies (PacBio HiFi, Nanopore) and scaffolding approaches (Hi-C, Strand-seq) to generate a new, near-gapless genome assembly for the reference cultivated sunflower genotype HA412HO. To our knowledge, this is the first time that Strand-seq data has been used to support the generation of a genome assembly outside animal species^22,23^. Strand-seq is a single-cell technology that enables sequencing of individual homologous chromosomes, providing directional information that can be used to scaffold and orient contigs, and to phase homologous chromosomes^23–26^. We recently developed a straightforward Strand-seq library preparation protocol that bypasses the need for cell cultures, allowing us to generate a Strand-seq dataset for cultivated sunflower. We used this Strand-seq dataset to examine the chromosome-scale structure of the HA412HO genome, demonstrating the usefulness of Strand-seq for genome assembly and analysis in plants. The resulting HA412HOv3 assembly provides a more complete representation of the sunflower genome, and a substantially improved resource for sunflower genetics, evolution, pangenomics, and breeding.

## Results and discussion

To generate a new assembly for the inbred HA412HO cultivar of sunflower, we combined multiple types of sequencing data: PacBio HiFi long reads (29X coverage, read N50 = 16.5 kbp), Oxford Nanopore long reads (36X coverage, read N50 = 41 kbp), and Hi-C^8^ (47.8X coverage), as well as Strand-seq data that we recently produced for HA412HO^27^. First, we compared primary assemblies generated by using the two long read data types (HiFi and Nanopore) separately or together. While all approaches produced highly contiguous assemblies, the HiFi-only assembly yielded a higher consensus QV (Merqury QV = 58.9) than the hybrid (Nanopore + HiFi) and Nanopore-only assemblies (QV = 55.8 and QV = 54.0, respectively; Table S1). Therefore, we decided to use the HiFi-only assembly as the main assembly, and to use the Nanopore-only assembly (which had a larger contig N50 of 149.7 Mbp vs. 68.7 Mbp for the HiFi-only assembly) as additional support and as a source of sequence to fill gaps and recover telomeric regions.

We then assessed the relative performance of Strand-seq and Hi-C for genome scaffolding (Fig. 1). Strand-seq has been successfully used to scaffold and phase human and animal genome assemblies, either by itself or in combination with Hi-C^23,28–30^. However, it has not been previously used to scaffold plant genomes, which can be considerably larger and more repeat-rich than animal genomes^21^. Both Hi-C and Strand-seq produced nearly identical, chromosome-length scaffolds (Fig 1a, b). Alignment of the Hi-C-scaffolded and Strand-seq-scaffolded HiFi-only assembly found that more than 99.996% of the aligned Strand-seq scaffolds mapped to just one Hi-C scaffold, and 99.991% of the aligned scaffolds had the same orientation. This confirms that Strand-seq data can provide useful orthogonal information for scaffolding and orienting contigs in plant genome assemblies (Table S2).

**Fig. 1:**
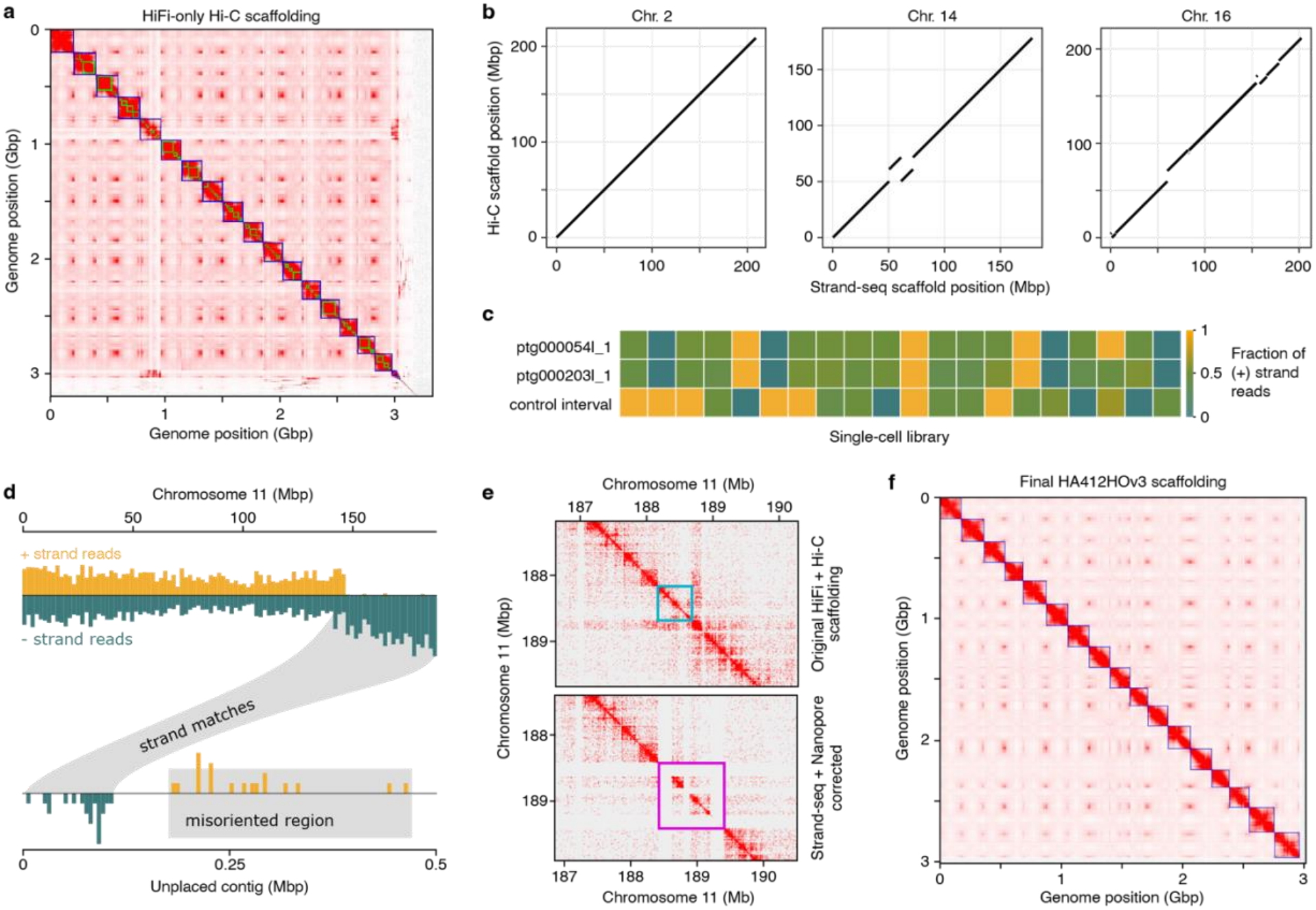
Evaluation of scaffolding for the HA412HO assembly. a, Hi-C contact map for the HiFi-only HA412HO assembly before manual curation and duplicate removal. Green squares represent contigs and blue squares represent chromosome-level scaffolds. **b,** Dot plots representing alignments between genome assemblies scaffolded with Hi-C (using YaHS^31^) or Strand-seq (using contiBAIT^29^), based on 504 contigs in the unscaffolded HA412HO HiFi-only assembly. Most chromosomes are represented by highly similar scaffolds (e.g., chromosome 2). In two of the Strand-seq scaffolds, including chromosome 14, a pair of adjacent 10 Mbp bins have been swapped. Such analysis artefacts can be easily corrected by examining the coordinates of bins from the same contig. Chromosome 16 showed the greatest differences between Hi-C and Strand-seq scaffolding, consistent with differences in how the two approaches represent this region (see also Fig. 2b). **c,** Example of Strand-seq scaffolding. The heatmap shows the fraction of forward-oriented read fragments for the 20 Strand-seq libraries with the most read pairs (min 21, max 27) on contig ptg000054l_1. Based on highly similar template strand orientations, Strand-seq located ptg000054l_1 near ptg000203l_1. We show chr17:100-105 Mbp as an arbitrary control interval. **d,** Analysis of 149 informative Strand-seq libraries located the unplaced contig Chr11AH.1 within Chr11:178.0-187.3 Mb and identified a large misorient on the unplaced contig itself. One example Strand-seq library for Chr11 and Chr11AH.1 is shown (this library alone can place Chr11AH.1 at >150 Mb on Chr11). **e,** Hi-C contact maps for the chromosome 11 region in which the Chr11AH.1 contig was integrated. The Chr11AH.1 (teal square) contig from the HiFi-only assembly could not be introduced into chromosome 11 without disrupting nearby Hi-C interactions (top panel). Introducing the corresponding region from the Nanopore assembly (purple square), which has an organization consistent with Strand-seq data, produces a continuous Hi-C contact pattern in the region (bottom panel). The Nanopore version of Chr11AH.1 contains two duplicated regions and one additional repetitive region, whereas the duplicated regions were collapsed into a single copy and the repetitive region was absent from the original HiFi assembly. No Hi-C reads could be mapped to these duplicated and repetitive regions with a mapping quality greater than 0, resulting in the white bands in the Hi-C contact map shown in the bottom panel. **f,** Hi-C contact map for the final HA412HOv3 assembly. Blue squares represent chromosomes.

Based on these results, we decided to use Hi-C data for primary scaffolding of the new HA412HO genome assembly, as this is a more established approach for scaffolding plant genomes, and used Strand-seq data for further curation and quality control of the assembly. We first scaffolded and manually curated both primary assemblies (HiFi-only and Nanopore-only) independently using Hi-C data. The two scaffolded assemblies were compared to each other, and the Nanopore-only assembly was used to correct errors and fill gaps in the HiFi-only assembly. The main corrections made during manual curation included improving the contiguity of the Hi-C contact map, adding seven previously unplaced contigs to the chromosomes (mainly at chromosome ends), and removing 24 contigs that showed 100% sequence identity to regions already present in the chromosomes. In addition, by comparing the HiFi and Nanopore assemblies, we added six telomeres that were not originally present in the HiFi assembly and filled 34 of the original 100 gaps using Nanopore sequences. Combined analysis of Strand-seq, Hi-C, and long reads also allowed integration of a previously unplaced contig, Chr11AH.1 (Fig 1d,e). Chr11AH.1 showed Hi-C interactions with chromosome 11, but could not be inserted without disrupting Hi-C interactions in surrounding regions. Manual inspection of strand states in 149 informative single-cell Strand-seq libraries situated Chr11AH.1 near the end of chromosome 11 (178.0-187.3 Mbp), and allowed us to discover a large misorient within Chr11AH.1 itself (Fig 1d). The corresponding region in the Nanopore assembly showed the same orientation suggested by Strand-seq, and included two duplicated regions that had been collapsed into a single copy in the HiFi assembly, as well as an additional ∼95 kbp duplicated segment that has high similarity to two other regions in the assembly. Replacing the collapsed region and Chr11AH.1 with the corresponding Nanopore sequence, including the surrounding duplicated and repetitive regions, allowed us to integrate Chr11AH.1 into chromosome 11 and obtain consistent Hi-C contact patterns (Fig. 1e). Finally, we used Strand-seq to perform global validation of sequence orientation and contig scaffolding, and to identify regions requiring further manual curation, by investigating any discrepancies in the assembly at the read level (see below), by entirely re-scaffolding the assembly with Strand-seq as a point of comparison (as in Fig 1), and by manually inspecting breakpointR^32^ plots of Strand-seq libraries aligned to the assembly to rule out large-scale mis-assemblies.

The resulting genome assembly, HA412HOv3, represents a considerable improvement over the previous version, HA412HOv2. Unlike other, more recent sunflower genome assemblies that are based on long read data^8,13^, HA412HOv2 was assembled using a combination of paired end, mate pair, and linked reads libraries, and was scaffolded using Hi-C data^8^. As a consequence, while HA412HOv2 provided a good representation of gene space and chromosome structure, it contained thousands of gaps and struggled to portray large repetitive regions – for example, it contained more than 90,000 gaps, and only 13 short telomeric sequences out of the expected 34. By contrast, HA412HOv3 contains only 68 gaps across its 3.06 Gbp of length and includes 30 out of 34 total telomeric regions (Table 1, Fig. 2a). Assembly statistics for HA412HOv3 are comparable to other recent high-quality sunflower genome assemblies; while HA412HOv3 includes more telomere sequences and has higher BUSCO scores than the YDS assembly^13^, it also has a higher number of contigs and gaps. Its main advantage, however, is the availability of multiple orthogonal sources of data, which allowed unusually thorough manual curation. For example, HA412HOv3 corrects all the misorients that Strand-seq data detected when it was aligned to the HA412HOv2 assembly^27^, including multiple large misorients on chromosome 16 (Fig. 2b). Mapping of Strand-seq data to HA412HOv3 revealed a cluster of six residual strand switches (measuring 2.7 Mbp in total) on chromosome 16. While these residual strand switches are near the position of the largest misorientation found in the HA412HOv2 assembly (Fig. 2b), none of them were among the 88 misorients originally identified by Strand-seq in the HA412HOv2 assembly^27^. These new observations could represent small misorients, but it is also possible that they are short assembly collapses or non-random Strand-seq read alignment errors in highly repetitive regions. We resolved this uncertainty by identifying Nanopore reads spanning these residual strand switches, which supported the current organization of the region based on HiFi and Hi-C reads. Nonetheless, the concentration of Hi-C-based scaffolding errors in HA412HOv2 and of inconsistencies between Hi-C and Strand-seq in HA412HOv3 in the same region of chromosome 16 suggests that it is particularly problematic, and that care should be taken when interpreting its organization in sunflower genome assemblies.

**Fig 2:**
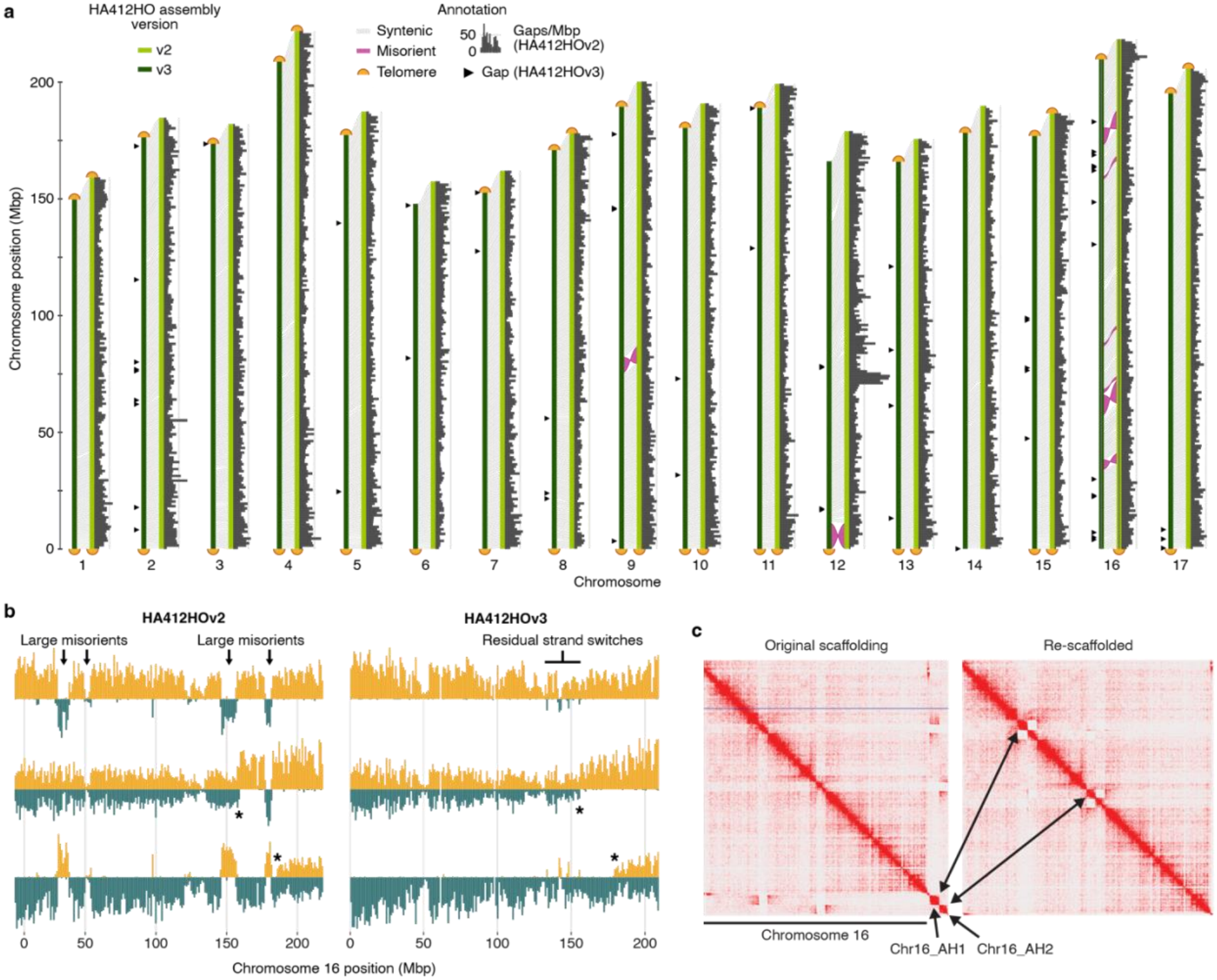
An improved sunflower genome assembly. a, Comparison of the v2 and v3 versions of the sunflower HA412HO genome assembly. Gaps, telomeres, and misorients that were corrected in v3 are highlighted. **b,** Comparison of the alignments of Strand-seq reads from three representative single-cell libraries to chromosome 16 of the HA412HOv2 assembly and of the HA412HOv3 assembly. All major misorients are corrected in HA412HOv3, although several smaller strand-switches remain unresolved. Asterisk: sister chromatid exchange. **c,** Example of two alternative haplotypes for chromosome 16. Contig Chr16_AH1 and Chr16_AH2 show strong interactions with two regions in the chromosome 16 scaffold. However, when Chr16_AH1 and Chr16_AH2 are placed within the chromosome 16 scaffold, patterns of Hi-C interactions are disrupted and no interactions are shown with regions that are immediately nearby. This supports the conclusion that these are alternative haplotypes rather than unplaced contigs.

**Table 1:** Assembly statistics. HA412HOv3 statistics are compared to the previous version of the HA412HO assembly and two recent sunflower genome assemblies: XRQ^11^ and YDS^13^. LAI = LTR Assembly Index; incidentally, LAI values are identical between HA412HOv3 and YDS.

|  | **HA412HOv3** | **HA412HOv2** | **HanXRQr2.0** | **YDS** |
|---|---|---|---|---|
| **Assembly size (Gbp)** | 3.06 | 3.22 | 3.01 | 3.02 |
| **Contig number** | 504 | 115,694 | 2,712 | 128 |
| **Contig N50 (Mbp)** | 68.7 | 13.49 | 2 | 153.9 |
| **Scaffold number** | 425 | 25,090 | 334 | 123 |
| **Scaffold N50 (Mbp)** | 176.98 | 187.41 | 176.49 | 177.86 |
| **% of assembly in 17 chromosomes** | 98.68 | 98.53 | 99.7 | 99.38 |
| **Nr. of gaps** | 68 | 90,642 | 2,385 | 21 |
| **BUSCO (C%)** | 99.1 | 99 | 97.3 | 98.4 |
| **BUSCO (S%)** | 81.1 | 81.5 | 83.9 | 85.3 |
| **BUSCO (D%)** | 17.9 | 17.5 | 13.4 | 13.1 |
| **TE proportion** | 80.19 | 83.56 | 80 | 81.85 |
| **LAI** | 25.85 | 15.08 | 12.65 | 25.85 |
| **Nr. of telomeres** | 30 | 13 | 3 | 22 |

While generating the HA412HOv3 assembly, we also found ten contigs (ranging in size from 370 kbp to 3.38 Mbp) that appeared to be alternate haplotypes of sequences already included in the assembly; these contigs showed strong Hi-C interactions with regions surrounding these sequences, but almost no interactions with the sequences themselves (Fig. 2c; Table S3). These alternate haplotypes likely represent residual regions of heterozygosity, which have been reported before in inbred cultivars of sunflower such as HA412HO^16^. While it is possible that maintenance of heterozygosity in these regions could be important for sunflower fitness, for example by preventing fixation of lethal alleles, further studies will be required to test this hypothesis.

A main advantage of a more contiguous and complete assembly for sunflower is the possibility of performing more accurate analyses of the distribution of repetitive sequences. As expected, gene distribution in the sunflower genome shows a strong correlation with the location of pericentromeric regions and with A and B compartments, which can be inferred from Hi-C data and are associated with more open and closed chromatin conformations, respectively (Fig. 3). In the HA412HOv3 assembly, gene-dense regions occur in A compartments and away from centromeres^33,34^ (Fig. S1), while B compartments show higher levels of CG methylation (Fig. S2). The distribution of repetitive sequences also shows correlations with A/B compartments and pericentromeric regions; interestingly, however, only long terminal repeat transposons (LTRs) are consistently associated with pericentromeric regions and B compartments, while other repeats appear to be more abundant in A compartments (Fig 3, Fig. S3-5). This negative correlation between LTRs and other repeats could be a consequence of the high abundance of LTRs, which account for 95% of all repeats and 73% of the whole genome; their concentration in pericentromeric regions therefore results in a “dilution” of the other repeat types in those regions. As has been shown before^34^, sunflower centromeres are characterized by high accumulation of a specific long interspersed nuclear element (LINE-1) sequence (Fig. 3f).

**Fig. 3:**
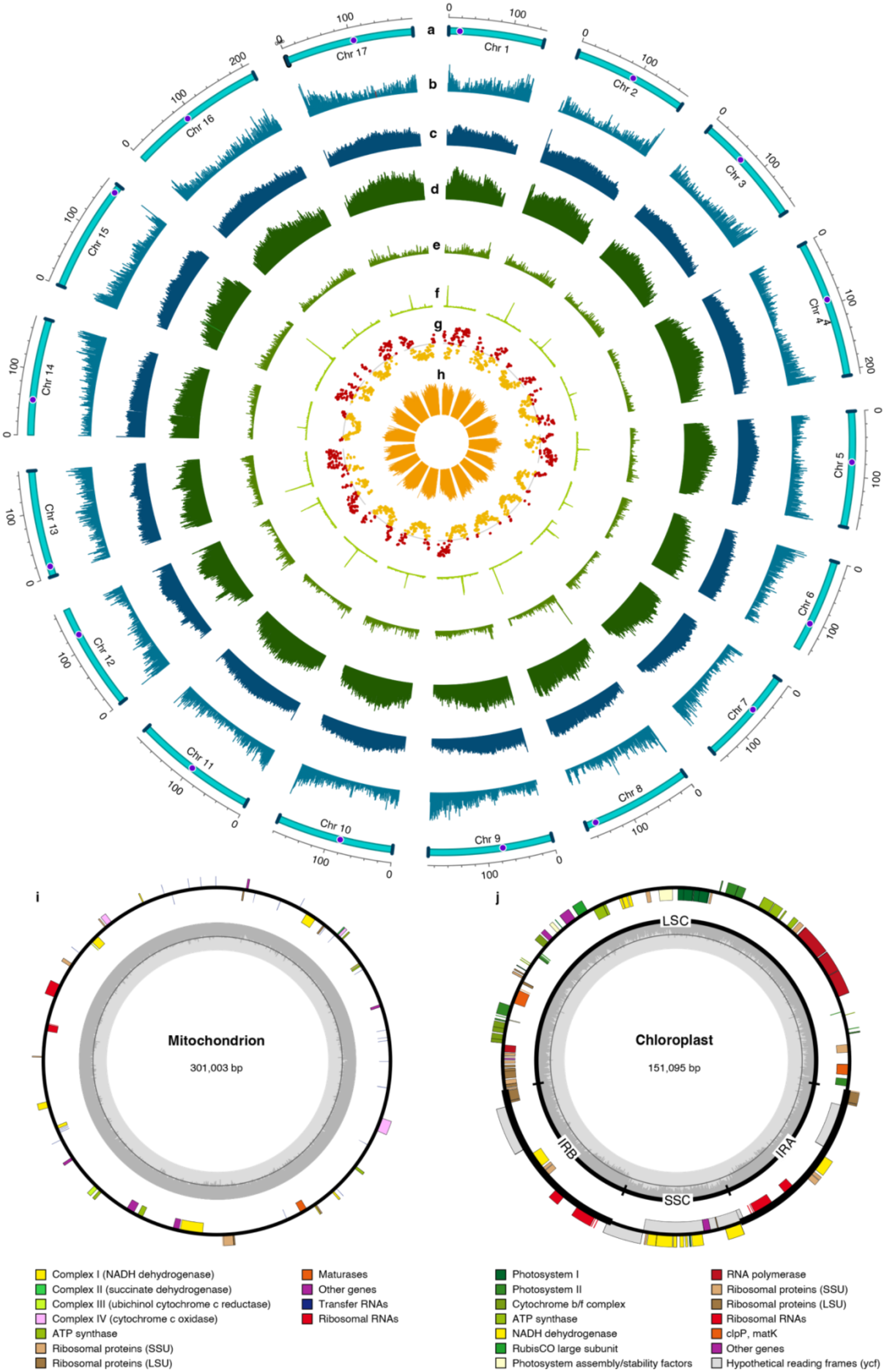
Features of the HA412HOv3 assembly. **a**, ideogram of the 17 sunflower chromosomes. Dark blue bars represent telomeres that are captured in the HA412HOv3 assembly. Purple dots represent the position of centromeres inferred using RepeatOBserver^36^ and the distribution of CENH3-associated repeats^34^. **b-f,** density plots for genes (**b**); all repetitive sequences (**c**); LTRs (**d**): DNA transposons (**e**); long interspersed nuclear elements (LINEs, **f**). **g,** A (red) and B (yellow) compartments determined from Hi-C data. Each dot represents a 2 Mbp window. **h,** Density plot for CpG methylation patterns. Values in panels b-f and h are reported for 1 Mbp intervals. **i,** Representation of the mitochondrion and **j,** chloroplast assembly for HA412HO. Annotated genes are shown as rectangles on the outermost trace, colour-coded by gene category. The position of the rectangles with respect to the black circle reflects the direction in which they are transcribed, with genes on the innermost side of the circle being transcribed in the sense (clockwise) orientation, and genes in the outermost side of the circle being transcribed in the antisense (counterclockwise) orientation. The darker grey bars in the internal light gray ring show sequence coverage across the two assemblies. The chloroplast genome assembly shows the typical quadripartite structure composed of a large single-copy (LSC) region, a small single-copy (SSC) region, and two inverted repeats (IRa and IRb). Both graph genomes produced complete, closed circular assemblies with one scaffold each.

We also used both HiFi and Nanopore data to produce independent assemblies for the HA412HO mitochondrion and chloroplast genomes (Fig. 3i,j). Overall, the Nanopore mitochondrion assembly provided a significantly more accurate reconstruction, producing a complete 301,003 bp genome. Moreover, the Nanopore mitochondrion assembly correctly resolved a 12,934 bp large repeat and captured all core genes. By contrast, the HiFi mitochondrion assembly erroneously missed an 18,444 bp segment containing the atp6 and cox2 genes and incorrectly duplicated 16,174 bp of single copy sequence. The Nanopore mitochondrion assembly represents a major improvement over the published HA412HO mitochondrion genome^35^, which relied on short reads that failed to span large repeats and collapsed a 46 bp tandem array in rrn26. The improved HA412HOv3 mitochondrion assembly and its updated annotation successfully recovered ten previously missing protein-coding genes, including nad1 and nad2, alongside five unannotated tRNAs, yielding a completely contiguous structure containing 66 total genes that perfectly matches the published small subgenomic circle length of 64,614 bp. The chloroplast genome was successfully assembled as single, fully contiguous, circular molecules of 151,095 bp; assemblies produced using either Nanopore or HiFi reads showed 100% sequence identity.

## Conclusions

The HA412HOv3 assembly provides a substantial improvement for one of the main reference genomes used in sunflower research. By combining PacBio HiFi, Oxford Nanopore, Hi-C, and Strand-seq data, we generated a 3.06 Gbp assembly containing only 68 gaps, recovering telomeric sequence for 30 of the 34 chromosome ends, correcting multiple misoriented regions present in HA412HOv2, and showing high gene-space completeness.

A key feature of this assembly is the use of multiple complementary datasets to resolve and validate a large, repetitive plant genome. HiFi and Nanopore sequencing provided high-quality long-read information, Hi-C supported chromosome-scale scaffolding, and Strand-seq provided chromosome-wide orientation and scaffolding information that was independent of physical contact frequency. This combined approach supported extensive manual curation of the assembly, allowing us to identify and resolve ambiguous regions. Additionally, to our knowledge this study represents the first use of Strand-seq data to support genome assembly in a plant species. Strand-seq scaffolding produced chromosome-scale structures that were highly concordant with Hi-C-based scaffolding, and Strand-seq alignments provided an independent way to detect and evaluate misplaced or misoriented sequences. These results show that Strand-seq can be a useful addition to the set of orthogonal datasets used to generate and validate high-quality plant genome assemblies, especially for large and repeat-rich genomes where contig placement and orientation remain challenging and require extensive manual curation. While the combination of different data types has obvious advantages (by compensating weaknesses or biases of individual sequencing approaches), improvements in assembly algorithms might still be required to fully leverage combinations of multiple data types; for example, in our hands hifiasm produced poorer assemblies when HiFi and Nanopore data were combined than when they were used individually (Table S1).

The improved contiguity of HA412HOv3 also allowed for a more complete characterization of genomic features, including distribution of repetitive sequences, A/B compartments, centromeric and pericentromeric regions, and telomeric sequences across the sunflower genome. Consistent with previous work^11,14^, LTR retrotransposons represent a dominant component of the genome and are enriched in pericentromeric and heterochromatic regions. The assembly also revealed candidate alternative haplotypes in an otherwise highly inbred line, suggesting that some regions of residual heterozygosity may persist even in reference cultivars. Although the biological significance of these regions remains to be determined, their detection illustrates the value of combining long-read assemblies with other long-range information (including Strand-seq, see Fig. 1d,e; 2c) for distinguishing true unplaced sequences from alternative haplotypes or assembly artefacts.

The nuclear, mitochondrial, and chloroplast assemblies presented here will support the sunflower research and breeding communities by facilitating future work on genome evolution, crop improvement, and comparative genomics. HA412HO is already widely used as a reference genotype, and a more complete and accurately oriented assembly will improve analyses that depend on precise genome coordinates, including read mapping, variant discovery, gene annotation, trait mapping, and comparative genomics. The new assembly will be particularly valuable for studies of structural variation, introgression, and pangenomic diversity, all of which are central to understanding sunflower evolution and to using its wild diversity for crop improvement. More broadly, this study illustrates how combining long reads, contact maps, and Strand-seq can improve the assembly and validation of complex plant genomes. As pangenome-scale genomic resources become widespread in breeding and research, approaches that provide accurate information on chromosome structure will be increasingly valuable for interpreting structural diversity within and between species.

## Methods

### Generation of sequencing data for HA412HO

High-molecular-weight (HMW) DNA was extracted from young leaves of HA412HO seedlings using a modified CTAB method^37^. A PacBio HiFi library was constructed and sequenced on a Revio instrument (PacBio, Menlo Park, CA, USA) at Canada’s Michael Smith Genome Science Centre, producing 87 Gbp of reads (read N50 = 16.5 kbp). For Nanopore sequencing, the same HMW DNA was size-selected on a BluePippin instrument (Sage Science, Beverly, MA USA), using 20kb and 40kb High-Pass cassettes. Sequencing libraries were built using the Ligation Sequencing Kit (SQK-LSK114; Oxford Nanopore Technologies, Oxford, UK) and sequenced on R10.4.1 flow cells on MinION devices. Base-calling was performed with Dorado v0.9.0 (https://github.com/nanoporetech/dorado) with the HERRO algorithm for read error correction^38^, resulting in 109 Gbp of reads (read N50 = 41 kbp). Three Hi-C libraries were generated from HA412HO young leaf tissue by Dovetail Genomics (Scotts Valley, CA, USA) and sequenced on a HiSeqX instrument (Illumina, San Diego, CA, USA) at the Centre d’expertise et des services Génome Québec, generating 146.5 Gbp of paired-end 150 bp reads^11^. Generation of Strand-seq libraries for HA412HO is described in Moxley *et al.* 2026^27^. Briefly, shoots of HA412HO seedlings were fed with a solution of 1 mM 5-Bromo-2’-deoxyuridine (BrdU) and 5 µM 5-fluorodeoxyuridine (5-FdU) for 72 hours. Nuclei were isolated from shoot apical meristems following Galbraith *et al.* 1983^39^ in a modified mammalian nuclei isolation buffer (NIB^40^; 15 mM Tris-HCl pH 7.5, 2 mM EDTA, 0.5 mM EGTA, 80 mM KCl, 10 mM NaCl, 0.1% (v/v) β-mercaptoethanol, 0.1% Triton X-100, 0.2 mM spermine, 0.5 mM spermidine, 0.1% phenylmethylsulfonyl fluoride). Nuclei were stained with Hoechst 33258 (5 µg/mL final concentration) and propidium iodide (5 µg/mL final concentration) and injected on a FACSAria Fusion (BD Biosciences, Franklin Lakes, NJ, USA) to isolate the BrdU+ nuclei. The sorted nuclei were dispensed and prepared for Strand-seq libraries using a variant of the OP-Strand-seq protocol ^41,42^. The resulting single nuclei libraries were sequenced with 75 bp paired-end reads using a mid-output kit on a NextSeq 550 instrument (Illumina, San Diego, CA, USA).

### Nuclear genome assembly and scaffolding

HiFi and Nanopore reads were assembled separately using Hi-C data with hifiasm v0.24.0-r702^43^. For the HiFi assembly (HiFi-only), we used the options -t 50 -h1 -h2 to incorporate the Hi-C reads during assembly. For the Nanopore assembly (Nanopore-only), we used the same parameters together with the --ont option^44^. After assembly, we ran purge_dups v8.30 to remove duplicated sequences^45^, setting the manual cutoffs to l = 8, m = 9, u = 400 for the HiFi assembly and l = 14, m = 16, u = 400 for the Nanopore assembly.

Scaffolding tests were performed independently on the HA412HO HiFi assembly using Hi-C and Strand-seq data. Scaffolding with the Hi-C data was performed using Juicer v1.6^46^ and YaHS v1.2.2^31^ with default parameters. Sequencing adapters were trimmed from Strand-seq reads with Cutadapt v1.8.1^47^ before mapping them to the HA412HO HiFi assembly with NextGenMap v0.5.5^48^. Unmapped reads and reads with mapping quality less than 10 were removed, and duplicate reads were marked. We used contiBAIT v1^29^ to scaffold the 504 contigs of the HiFi assembly. contiBAIT is a binned analysis to prevent Strand-seq strand states being disrupted by SCEs. Therefore, we used 10 Mbp bins/pseudocontigs, discarded those with fewer than 20 aligned reads, and performed scaffolding with cluster/recluster set to 12. Because contiBAIT arbitrarily assigns strand orientation (+) or (-) to scaffolds based on the majority strand orientation of pseudocontigs^29^, additional information is required to correctly orient scaffolds. This is straightforward when adjacent bins from the same contig are considered: if they appear in reverse order in a scaffold, then the strand orientation of all bins in that scaffold should be swapped (i.e., replacing (+) with (-) and vice versa). We wrote a custom Python script to perform this operation on the contiBAIT output, which consists of tables detailing the scaffold, order, and orientation of each contig. We used bedtools v2.27.1^49^ to produce the FASTA sequences corresponding to the scaffolds in the contiBAIT output. The Strand-seq-scaffolded and Hi-C-scaffolded assemblies were mapped against each other using minimap2^50^ with the asm5 preset parameters, keeping only alignments with mapping quality of at least 30 to generate genome dotplots.

To build the final HA412HOv3 assembly, the contigs generated by hifiasm were scaffolded using Hi-C data. Juicer^46^ was used to align the Hi-C reads to both the HiFi-only and Nanopore-only assemblies, and the resulting merged_nodups.txt outputs were converted into input for YaHS v1.2.2 using custom AWK scripts (https://github.com/ericgonzalezs/Ha412_T2T). YaHS was then run using default parameters. The resulting HiFi-only and Nanopore-only scaffolded assemblies were manually curated using the complete 3D-DNA pipeline (https://github.com/aidenlab/3d-dna): Hi-C reads were aligned again with Juicer^46^, and run-asm-pipeline.sh was executed with the -r 0 option. Juicebox v1.11.08^51^ was used to visualize the Hi-C contact maps and perform manual curation, including the incorporation of additional contigs into the assembly, the removal of duplicates, and the correction of other assembly errors. We then used a custom script to generate the corrected FASTA file from the .assembly file obtained from Juicebox after manual curation. Subsequently, gaps in the manually curated HiFi-only assembly were identified and filled, incorporating sequences from the manually curated Nanopore-only assembly. Minimap2 v2.17-r941(https://academic.oup.com/bioinformatics/article/34/18/3094/4994778?login=false) and AnchorWave v1.2.5 (https://www.pnas.org/doi/10.1073/pnas.2113075119minimap2) alignments were used to identify the corresponding regions, and custom Python scripts using pysam were used to extract the precise sequences missing from the HiFi assembly. To incorporate these regions into the final assembly, we generated an .assembly file and used a custom R script with tidySeq to modify and generate the final FASTA file accordingly (https://github.com/BioGenies/tidysq). Missing telomeres were recovered using sequences from the Nanopore-only assembly and unassigned contigs from the HiFi-only assembly (https://github.com/ericgonzalezs/Ha412_T2T). Contig and scaffold N50 were calculated using the R package CNEr^52^. BUSCO v6.0.0^53^ with the eudicotyledons_odb12 lineage was used to assess assembly completeness. Merqury v1.4.1^54^ was used to calculate QV scores. Assembly quality was evaluated using the LTR Assembly Index (LAI), which quantifies assembly continuity based on the proportion of intact LTR retrotransposons^55,56^. LTR candidates were detected independently using LTRharvest and LTR_FINDER_parallel, and the combined results were refined with LTR_retriever v2.9.0^55,56^ to obtain a high-confidence set of intact LTR elements. The final LAI score was then computed with the LAI module of LTR_retriever. We used a custom R script to create joint per-cell plots for Chr11 and Chr11AH.1, with which we manually identified the orientation and location of Chr11AH.1. Introduction of the nanopore sequence for the Chr11AH.1 introduced two additional gaps in the assembly.

InvertypeR v1^57^ was used to detect misorients using Strand-seq data, with discover_breakpointr_inversions = T, adjust_method = ’all’. As Ha412HO is an inbred cultivar, it was treated as a haploid sample, interpreting any “haploid inversion” called by InvertypeR as a misoriented sequence in the genome assembly.

### Nuclear genome features annotation

Gene annotation was performed using BRAKER3 (v.3.0.8)^58^, incorporating both protein and transcriptome evidence. Transcriptome evidence was obtained from the databases and samples listed in Table S4. Transposable elements (TE) were annotated with Extensive de-novo TE Annotator (EDTA) v2.3^59^ using the settings --species others --step all --anno 1 --sensitive 1 --evaluate 0 --force 1. TEsorter^60^ was used to further classify the LTRs identified by EDTA. Putative centromere positions were annotated using both RepeatOBserver^36^ and confirmed by blasting the ChIPseq identified LINE-L1 element (pHaCENH3CL20-1, GenBank accession number: LC075745)^34^ to each chromosome. Genome-wide methylation pattern was obtained from Nanopore signal data using Dorado with the super-accurate model (*sup*) and the compatible 5mCG/5hmCG modified-base model (*5mCG_5hmCG*). Reads were simultaneously aligned to the HA412HOv3 assembly using the *--reference* option, and CpG-context 5-methylcytosine and 5-hydroxymethylcytosine probabilities were retained in the MM and ML tags of the resulting BAM files. Modkit v.0.4.4 (https://github.com/nanoporetech/modkit) was then used to manipulate the BAM files and generate summary statistics. FANC v0.9.28^61^ was used to create a binned, normalized Hi-C contact matrix to calculate highly interacting regions. FANC assigns A/B compartments based on Hi-C matrix eigenvectors and GC content, with actively transcribed A compartments usually associated with GC-rich regions. However, as Ha412HOv3 shows elevated GC content in centromeres relative to other regions of the chromosome, eigenvector values were manually assigned to label compartments containing centromeres as B compartments.

### Chloroplast and mitochondrial genome assemblies and annotations

HiFi and ONT reads were filtered using fastp^62^ with default parameters applied to trim adapter sequences and filter out low-quality bases (Q>20). Three pipelines were benchmarked to determine which would produce the best organelle genomes assemblies. The Oatk pipeline^63^ is a modular long-read organelle assembly toolkit that exploits assembly graph structure and conserved organelle gene Hidden Markov Models to extract and circularize chloroplast and mitochondrial genomes. PMAT^64^ is a general long-read organelle assembly pipeline based on iterative read recruitment and *de novo* assembly, applicable to both chloroplast and mitochondrial genomes but with limited plastid-specific filtering. TIPPo^65^ is an organelle-specific, reference-free assembly pipeline that uses deep-learning-based plastid read classification (TIARA) and k-mer refinement to reduce nuclear plastid DNA sequences (NUPTs) and improve assembly accuracy.

Only TIPPo was able to assemble a complete genome for both the mitochondrion and chloroplast. Oatk assembled the reads but failed to extract the target organelles, requiring manual inspection with Bandage^66^ to extract the sub genome graph using BLAST hits against the assembled contigs. PMAT was able to output a contig assembly graph but not closed assemblies. The initial assemblies for both mitochondrion and chloroplast genomes were produced in GFA (Graphical Fragment Assembly) format, which retains graph information on the assembly paths and potential structural alternatives. To obtain contiguous FASTA sequences from these graphs, we employed the gfa2fasta-cycle.py script provided in the TIPPo repository (https://github.com/Wenfei-Xian/TIPP/blob/main/src/gfa2fasta-cycle.py).

A mean coverage of 84X HiFi reads were used to assemble the chloroplast genome, with a final alignment error rate of 0.16%, and the mitochondrial genome assembled into a single contig of 298,139 bp using 391X and alignment error rate of 0.24%. The same pipeline was applied to the Nanopore reads, yielding a mitochondrial assembly of 301,003 bp and a chloroplast assembly of 151,095 bp. Mitochondrion assembly was compared to the published HA412 mitochondrial genome^35^ (GenBank KF815390.1) with nucmer and dnadiff (MUMmer^67^ 4.0.1). The HiFi assembly proved structurally incomplete despite being contiguous and was entirely contained within the Nanopore assembly. Functional annotation of the mitochondrial genome was performed using PMGA^68^ (v4) (https://github.com/implad-bix/PMGA), with the annotation verified against the assembly used as input. The annotation recovered the expected angiosperm mitochondrial gene set. Plastid-derived insertions, including psaA and petG, were excluded as pseudogenes based on BLASTN identity to the HA412HO chloroplast genome. The chloroplast genome annotation was produced using Chlorobox / GeSeq^69,70^ and identified the canonical plastid gene set including photosystem (psa/psb), cytochrome b6f (pet), ATP synthase (atp), NDH complex (ndh), ribosomal proteins, and duplicated rRNA operon genes. All annotations were manually inspected to confirm gene integrity.

## Author contributions

MT and LHR conceptualized the study; MT, VCTH, DRM, YW, DDC produced the raw data for the assembly; EGGS, XZ, VCTH, DRM, CE, RH, JW analyzed the data; SH, PML, LHR, MT provided supervision and funding; MT, EGGS, VCTH, DRM wrote the manuscript, with contributions from all authors

## Acknowledgements

This work was supported by an NSERC Discovery Grant to MT (RGPIN-2023-03344) and LHR (RGPIN-2022-03002), a New Frontier in Research Fund grant (NFRFG-2022-00078) to MT and LHR, and a CFI-JELF award to MT (AWD-028965). Strand-seq work in the Lansdorp lab is funded by grants from Genome Canada, Genome BC (323ECC), the B.C. government and the B.C. Cancer Foundation as well as grants from the Canadian Institutes of Health Research (PJT-159787 and PWUZ GR028457), the Canadian Foundation for Innovation (#40044 and #43153) and the U.S. National Institutes of Health (U24 HG007497 RPPR). VCTH is supported by a UK Ember Fellowship, the Isaac Newton Trust – School of Biological Sciences Seed Fund, and the Gatsby Foundation. We thank Andy Johnson at ubcFLOW for support with flow cytometry experiments; Winnie Cheung for technical and logistic support; current and past members of the Terry Fox Flow Cytometry core facility for excellent technical support with sorting of nuclei. We thank Trang Nguyen, Mianne Lee, and Tiffany Leung, the other current members of the Strand-seq core facility (https://www.bccrc.ca/dept/tfl/services/strand-seq-core), for efficient data production and expert technical assistance.

## References

1 Hu, J., Seiler, G. & Kole, C. Genetics, genomics and breeding of sunflower. (CRC press, 2010).

2 Pilorgé, E. Sunflower in the global vegetable oil system: situation, specificities and perspectives. OCL 27, 34 (2020).

3. Blackman, B. K., et al. Sunflower domestication alleles support single domestication center in eastern North America. Proc. Natl. Acad. Sci. USA 108, 14360–14365 (2011).

4 Putt, E. D. Early history of sunflower. Sunflower technology and production 35, 1–19 (1997).

5 Bock, D. G., Kantar, M. B. & Rieseberg, L. H. in Population Genomics: Crop Plants 113–141 (Springer, 2020).

6 Kane, N. C. et al. Sunflower genetic, genomic and ecological resources. Mol Ecol Resour 13, 10–20 (2013).

7 Seiler, G. J., Qi, L. L. & Marek, L. F. Utilization of sunflower crop wild relatives for cultivated sunflower improvement. Crop Science 57, 1083–1101 (2017).

8 Huang, K. et al. The genomics of linkage drag in inbred lines of sunflower. Proceedings of the National Academy of Sciences 120, e2205783119 (2023).

9 Todesco, M. et al. Massive haplotypes underlie ecotypic differentiation in sunflowers. Nature 584, 602–607 (2020).

10 White, J. R. et al. Understanding genetic architecture overcomes tradeoffs between seed quality and insect resistance. Theoretical and Applied Genetics 138, 173 (2025).

11 Badouin, H. et al. The sunflower genome provides insights into oil metabolism, flowering and Asterid evolution. Nature 546, 148–152 (2017).

12 Wang, S. et al. Haplotype-resolved chromosome-level genome of hexaploid Jerusalem artichoke provides insights into its origin, evolution, and inulin metabolism. Plant Communications 5 (2024).

13 Yi, L. et al. Chromosome-level genome assemblies of sunflower oilseed and confectionery cultivars. Scientific Data 12, 24 (2025).

14 Staton, S. E. et al. The sunflower (*Helianthus annuus* L.) genome reflects a recent history of biased accumulation of transposable elements. Plant J. 72, 142–153 (2012).

15 Miller, J., Gulya, T. & Vick, B. Registration of three maintainer (HA 456, HA 457, and HA 412 HO) high-oleic oilseed sunflower germplasms. Crop science 46, 2728 (2006).

16 Hubner, S. et al. Sunflower pan-genome analysis shows that hybridization altered gene content and disease resistance. Nat. Plants 5, 54–62 (2019).

17 Todesco, M. et al. Genetic basis and dual adaptive role of floral pigmentation in sunflowers. Elife 11, e72072 (2022).

18 Gao, L. et al. Genetic and phenotypic analyses indicate that resistance to flooding stress is uncoupled from performance in cultivated sunflower. New Phytologist 223, 1657–1670 (2019).

19 Temme, A. A., Kerr, K. L., Masalia, R. R., Burke, J. M. & Donovan, L. A. Key traits and genes associate with salinity tolerance independent from vigor in cultivated sunflower. Plant physiology 184, 865–880 (2020).

20 Barstow, A. C., Prasifka, J. R., Attia, Z., Kane, N. C. & Hulke, B. S. Genetic mapping of a pollinator preference trait: Nectar volume in sunflower (*Helianthus annuus* L.). Frontiers in Plant Science 13, 1056278 (2022).

21 Kong, W., Wang, Y., Zhang, S., Yu, J. & Zhang, X. Recent advances in assembly of complex plant genomes. Genomics, Proteomics & Bioinformatics 21, 427–439 (2023).

22 Nurk, S. et al. The complete sequence of a human genome. Science 376, 44–53 (2022).

23 Hills, M. et al. Construction of whole genomes from scaffolds using single cell strand-seq data. International journal of molecular sciences 22, 3617 (2021).

24 Falconer, E. et al. DNA template strand sequencing of single-cells maps genomic rearrangements at high resolution. Nature methods 9, 1107–1112 (2012).

25 Porubský, D. et al. Direct chromosome-length haplotyping by single-cell sequencing. Genome research 26, 1565–1574 (2016).

26 Sanders, A. D., Falconer, E., Hills, M., Spierings, D. C. & Lansdorp, P. M. Single-cell template strand sequencing by Strand-seq enables the characterization of individual homologs. Nature Protocols 12, 1151–1176 (2017).

27 Moxley, D. R., et al. Plant Strand-seq reveals chromosome structurel variation and genome-wide patterns of DNA damage bioRxiv (2026).

28 Hanlon, V. C., Porubsky, D. & Lansdorp, P. M. in Haplotyping: Methods and Protocols 183–200 (Springer, 2022).

29 O’Neill, K. et al. Assembling draft genomes using contiBAIT. Bioinformatics 33, 2737–2739 (2017).

30 Porubsky, D. et al. Fully phased human genome assembly without parental data using single-cell strand sequencing and long reads. Nature biotechnology 39, 302–308 (2021).

31 Zhou, C., McCarthy, S. A. & Durbin, R. YaHS: yet another Hi-C scaffolding tool. Bioinformatics 39, btac808 (2023).

32 Porubsky, D. et al. breakpointR: an R/Bioconductor package to localize strand state changes in Strand-seq data. Bioinformatics 36, 1260–1261 (2020).

33 Fortin, J.-P. & Hansen, K. D. Reconstructing A/B compartments as revealed by Hi-C using long-range correlations in epigenetic data. Genome Biol 16, 180 (2015).

34 Nagaki, K., Tanaka, K., Yamaji, N., Kobayashi, H. & Murata, M. Sunflower centromeres consist of a centromere-specific LINE and a chromosome-specific tandem repeat. Frontiers in plant science 6, 912 (2015).

35 Grassa, C. J., Ebert, D. P., Kane, N. C. & Rieseberg, L. H. Complete mitochondrial genome sequence of sunflower (*Helianthus annuus* L.). Genome Announcements 4, e00981–00916 (2016).

36 Elphinstone, C., Elphinstone, R., Todesco, M. & Rieseberg, L. H. RepeatOBserver: tandem repeat visualisation and putative centromere detection. Molecular Ecology Resources 25, e14084 (2025).

37 Stoffel, K. et al. Development and application of a 6.5 million feature Affymetrix Genechip® for massively parallel discovery of single position polymorphisms in lettuce (*Lactuca* spp.). BMC genomics 13, 1–17 (2012).

38 Stanojević, D., Lin, D., Nurk, S., de Sessions, P. F. & Šikić, M. Telomere-to-telomere assembly using HERRO-corrected Simplex nanopore reads. Nature, 1–3 (2026).

39 Galbraith, D. W. et al. Rapid flow cytometric analysis of the cell cycle in intact plant tissues. Science 220, 1049–1051 (1983).

40 Brind’Amour, J. & Lansdorp, P. M. Analysis of repetitive DNA in chromosomes by flow cytometry. Nature methods 8, 484–486 (2011).

41 Hanlon, V. C. et al. Construction of Strand-seq libraries in open nanoliter arrays. Cell reports methods 2 (2022).

42 Porubsky, D. et al. Human de novo mutation rates from a four-generation pedigree reference. Nature 643, 427–436 (2025).

43 Cheng, H., Concepcion, G. T., Feng, X., Zhang, H. & Li, H. Haplotype-resolved de novo assembly using phased assembly graphs with hifiasm. Nature methods 18, 170–175 (2021).

44 Cheng, H. et al. Efficient near-telomere-to-telomere assembly of nanopore simplex reads. Nature, 1–8 (2026).

45 Guan, D. et al. Identifying and removing haplotypic duplication in primary genome assemblies. Bioinformatics 36, 2896–2898 (2020).

46 Durand, N. C. et al. Juicer provides a one-click system for analyzing loop-resolution Hi-C experiments. Cell systems 3, 95–98 (2016).

47 Martin, M. Cutadapt removes adapter sequences from high-throughput sequencing reads. *EMBnet*. journal 17, 10–12 (2011).

48 Sedlazeck, F. J., Rescheneder, P. & Von Haeseler, A. NextGenMap: fast and accurate read mapping in highly polymorphic genomes. Bioinformatics 29, 2790–2791 (2013).

49 Quinlan, A. R. & Hall, I. M. BEDTools: a flexible suite of utilities for comparing genomic features. Bioinformatics 26, 841–842 (2010).

50 Li, H. Minimap2: pairwise alignment for nucleotide sequences. Bioinformatics 34, 3094–3100 (2018).

51 Durand, N. C. et al. Juicebox provides a visualization system for Hi-C contact maps with unlimited zoom. Cell systems 3, 99–101 (2016).

52 Tan, G., Polychronopoulos, D. & Lenhard, B. CNEr: a toolkit for exploring extreme noncoding conservation. PLoS Computational Biology 15, e1006940 (2019).

53 Simão, F. A., Waterhouse, R. M., Ioannidis, P., Kriventseva, E. V. & Zdobnov, E. M. BUSCO: assessing genome assembly and annotation completeness with single-copy orthologs. Bioinformatics 31, 3210–3212 (2015).

54 Rhie, A., Walenz, B. P., Koren, S. & Phillippy, A. M. Merqury: reference-free quality, completeness, and phasing assessment for genome assemblies. Genome Biol 21, 245 (2020).

55 Ou, S., Chen, J. & Jiang, N. Assessing genome assembly quality using the LTR Assembly Index (LAI). Nucleic acids research 46, e126–e126 (2018).

56 Ou, S. & Jiang, N. LTR_retriever: a highly accurate and sensitive program for identification of long terminal repeat retrotransposons. Plant physiology 176, 1410–1422 (2018).

57 Hanlon, V. C., Mattsson, C.-A., Spierings, D. C., Guryev, V. & Lansdorp, P. M. InvertypeR: Bayesian inversion genotyping with Strand-seq data. BMC genomics 22, 582 (2021).

58 Gabriel, L. et al. BRAKER3: Fully automated genome annotation using RNA-seq and protein evidence with GeneMark-ETP, AUGUSTUS, and TSEBRA. Genome research 34, 769–777 (2024).

59 Su, W., Ou, S., Hufford, M. B. & Peterson, T. A tutorial of EDTA: extensive de novo TE annotator. Plant Transposable Elements: Methods and Protocols, 55–67 (2021).

60 Zhang, R.-G. et al. TEsorter: an accurate and fast method to classify LTR-retrotransposons in plant genomes. Horticulture Research 9, uhac017 (2022).

61 Kruse, K., Hug, C. B. & Vaquerizas, J. M. FAN-C: a feature-rich framework for the analysis and visualisation of chromosome conformation capture data. Genome Biol 21, 303 (2020).

62 Chen, S., Zhou, Y., Chen, Y. & Gu, J. fastp: an ultra-fast all-in-one FASTQ preprocessor. Bioinformatics 34, i884–i890 (2018).

63 Zhou, C. et al. Oatk: a de novo assembly tool for complex plant organelle genomes. Genome Biol 26, 235 (2025).

64 Bi, C. et al. PMAT: an efficient plant mitogenome assembly toolkit using low-coverage HiFi sequencing data. Horticulture research 11, uhae023 (2024).

65 Xian, W. et al. TIPPo: a user-friendly tool for de novo assembly of organellar genomes with high-fidelity data. Molecular biology and evolution 42, msae247 (2025).

66 Wick, R. R., Schultz, M. B., Zobel, J. & Holt, K. E. Bandage: interactive visualization of de novo genome assemblies. Bioinformatics 31, 3350–3352 (2015).

67 Marçais, G. et al. MUMmer4: A fast and versatile genome alignment system. PLoS computational biology 14, e1005944 (2018).

68 Li, J., Ni, Y., Lu, Q., Chen, H. & Liu, C. PMGA: A plant mitochondrial genome annotator. Plant communications 6 (2025).

69 Greiner, S., Lehwark, P. & Bock, R. OrganellarGenomeDRAW (OGDRAW) version 1.3. 1: expanded toolkit for the graphical visualization of organellar genomes. Nucleic acids research 47, W59–W64 (2019).

70 Tillich, M. et al. GeSeq–versatile and accurate annotation of organelle genomes. Nucleic acids research 45, W6–W11 (2017).

