## Supplementary Material for "An improved sunflower genome assembly enabled by plant Strand-seq"

**Table S1:** Assembly statistics for primary assemblies using different sets of long read data, compared to the final HA412HOv3 assembly

| | Assembly statistics (after YaHS scaffolding and before manual curation) | | | Final assembly |
|---|---:|---:|---:|---:|
| **Assemblies** | **Nanopore** | **Nanopore + HiFi** | **HiFi** | **HA412HOv3** |
| **Assembly size (Gbp)** | 3.07 | 3.06 | 3.06 | 3.06 |
| **Contig number** | 1271 | 478 | 504 | 504 |
| **Contig N50 (Mbp)** | 149.7 | 147.9 | 68.7 | 68.7 |
| **Scaffold number** | 1281 | 487 | 457 | 425 |
| **Scaffold N50 (Mbp)** | 177.37 | 176.89 | 177.42 | 176.98 |
| **% of assembly in 17 chromosomes** | 97.7 | 97.84 | 98.27 | 98.68 |
| **Nr. of gaps** | 24 | 28 | 100 | 68 |
| **Busco (C %)** | 99.1 | 99.1 | 99.1 | 99.1 |
| **Busco (S %)** | 81.7 | 81.3 | 81.1 | 81.1 |
| **Busco (D %)** | 17.4 | 17.8 | 18 | 17.9 |
| **TE proportion (%)** | 81.88 | NA | 82.03 | 80.19 |
| **LAI** | 24.63 | 24.62 | 25.05 | 25.85 |
| **Nr. of telomeres** | 27 | 26 | 24 | 30 |
| **Merqury QV** | 54 | 55.8 | 58.9 | 58.9 |

**Table S2:** Assembly statistics for HiFi only assembly scaffolded using Hi-C or Strand-seq data. All statistics are based on the 17 chromosomes only, excluding all other contigs. Synteny coverage was calculated from Minimap2 alignments analyzed with SyRI. All regions identified as syntenic by SyRI were used to calculate the percentage of each assembly for which syntenic regions could be found in the other assembly.

| Assemblies | Strand-seq | Hi-C |
| --- | ---: | ---: |
| **17-chromosome assembly size (Gbp)** | 3.001 | 3.009 |
| **Synteny coverage between assemblies (%)** | 98.57 | 98.35 |
| **BUSCO (C %)** | 98.2 | 99.1 |
| **BUSCO (S %)** | 80.8 | 81.5 |
| **BUSCO (D %)** | 17.4 | 17.6 |
| **Merqury QV** | 60.25 | 60.73 |

**Table S3:** Alternative haplotypes identified in the HA412HOv3 assembly and their approximate position within the chromosomes.

| Alternative Haplotype | Size | Chromosome | Start | End |
| --- | --- | --- | --- | --- |
| Ha412HOv3Chr02AH.1 | 3376405 | Ha412HOv3Chr02 | 125205670 | 128582076 |
| Ha412HOv3Chr02AH.2 | 571000 | Ha412HOv3Chr02 | 88716481 | 89287480 |
| Ha412HOv3Chr02AH.3 | 500000 | Ha412HOv3Chr02 | 88216481 | 88716480 |
| Ha412HOv3Chr02AH.4 | 1369579 | Ha412HOv3Chr02 | 162558481 | 163928059 |
| Ha412HOv3Chr02AH.5 | 520000 | Ha412HOv3Chr02 | 163168481 | 163688480 |
| Ha412HOv3Chr12AH.1 | 1125000 | Ha412HOv3Chr12 | 78010773 | 79135772 |
| Ha412HOv3Chr16AH.1 | 2053215 | Ha412HOv3Chr16 | 33290121 | 35343335 |
| Ha412HOv3Chr16AH.2 | 1740000 | Ha412HOv3Chr16 | 20936906 | 22676905 |
| Ha412HOv3Chr16AH.3 | 370000 | Ha412HOv3Chr16 | 46236906 | 46606905 |
| Ha412HOv3Chr16AH.4 | 883078 | Ha412HOv3Chr16 | 71694984 | 72578061 |

**Table S4:** RNAseq dataset used to support gene annotation.

| RNA Data Set | ID |
| --- | --- |
| Barnhart et al. (2022) | SRR13858250 |
| Barnhart et al. (2022) | SRR13858249 |
| Barnhart et al. (2022) | SRR13858251 |
| Barnhart et al. (2022) | SRR13858264 |
| Barnhart et al. (2022) | SRR13858254 |
| Barnhart et al. (2022) | SRR13858257 |
| Barnhart et al. (2022) | SRR13858260 |
| Barnhart et al. (2022) | SRR13858261 |
| Badouin et al. (2017) | SRR4996843 |
| Badouin et al. (2017) | SRR4996812 |
| Badouin et al. (2017) | SRR4996835 |
| Badouin et al. (2017) | SRR4996829 |
| Badouin et al. (2017) | SRR4996813 |
| Badouin et al. (2017) | SRR4996830 |
| Badouin et al. (2017) | SRR4996793 |
| Badouin et al. (2017) | SRR4996822 |
| Badouin et al. (2017) | SRR4996799 |
| Ranathunge et al. (2018) | SRR6061891 |
| Ranathunge et al. (2018) | SRR6061896 |
| Ranathunge et al. (2018) | SRR6061886 |
| Ranathunge et al. (2018) | SRR6061887 |
| Ranathunge et al. (2018) | SRR6061914 |
| Ranathunge et al. (2018) | SRR6061902 |
| Brooks et al. (2023) | SRR24162711 |
| Brooks et al. (2023) | SRR24162720 |
| Brooks et al. (2023) | SRR24162725 |
| Brooks et al. (2023) | SRR24162746 |
| Brooks et al. (2023) | SRR24162756 |
| Brooks et al. (2023) | SRR24162759 |
| Brooks et al. (2023) | SRR24162762 |

| | |
| --- | --- |
| Brooks et al. (2023) | SRR24162764 |
| Brooks et al. (2023) | SRR24162768 |
| Brooks et al. (2023) | SRR24162784 |
| Brooks et al. (2023) | SRR24162789 |
| Brooks et al. (2023) | SRR24162795 |
| Brooks et al. (2023) | SRR24162799 |
| Brooks et al. (2023) | SRR24162800 |
| Brooks et al. (2023) | SRR24162805 |
| Brooks et al. (2023) | SRR24162806 |
| Brooks et al. (2023) | SRR24162809 |
| Brooks et al. (2023) | SRR24162816 |
| Brooks et al. (2023) | SRR24162834 |
| Brooks et al. (2023) | SRR24162844 |
| Brooks et al. (2023) | SRR24162846 |
| Brooks et al. (2023) | SRR24162853 |
| Brooks et al. (2023) | SRR24162863 |
| Brooks et al. (2023) | SRR24162868 |
| Brooks et al. (2023) | SRR24162876 |
| Brooks et al. (2023) | SRR24162882 |
| Brooks et al. (2023) | SRR24162886 |
| INRAE unpublished | ANN1064_leaf_CT_4-b_LB |
| INRAE unpublished | ANN1064_leaf_HS_1_LB |
| INRAE unpublished | ANN1064_leaf_WS_1_LB |
| INRAE unpublished | ANN1064_ovary_CT_2_LB |
| INRAE unpublished | ANN1064_ovary_HS_4_LB |
| INRAE unpublished | ANN1064_ovary_WS_3_LB |
| INRAE unpublished | ANN1184_anthere_CT_3_LB |
| INRAE unpublished | ANN1184_anthere_HS_3_LB |
| INRAE unpublished | ANN1184_anthere_WS_2_LB |
| INRAE unpublished | ANN1184_leaf_CT_1_LB |
| INRAE unpublished | ANN1184_leaf_HS_1_LB |
| INRAE unpublished | ANN1184_leaf_WS_3_LB |

| | |
| --- | --- |
| INRAE unpublished | ANN1184_nectary_CT_3_LB |
| INRAE unpublished | ANN1184_nectary_HS_1_LB |
| INRAE unpublished | ANN1184_nectary_WS_2_LB |
| INRAE unpublished | ANN1184_ovary_CT_3_LB |
| INRAE unpublished | ANN1184_ovary_HS_1_LB |
| INRAE unpublished | ANN1184_ovary_WS_1_LB |
| INRAE unpublished | ANN1184_pistil_CT_1_LB |
| INRAE unpublished | ANN1184_pistil_HS_2-b_LB |
| INRAE unpublished | ANN1184_pistil_WS_2-b_LB |
| INRAE unpublished | ANN1430_anthere_CT_3_LB |
| INRAE unpublished | ANN1430_anthere_HS_1_LB |
| INRAE unpublished | ANN1430_anthere_WS_2_LB |
| INRAE unpublished | ANN1430_leaf_CT_2_LB |
| INRAE unpublished | ANN1430_leaf_HS_2_LB |
| INRAE unpublished | ANN1430_leaf_WS_3-b_LB |
| INRAE unpublished | ANN1430_nectary_CT_2_LB |
| INRAE unpublished | ANN1430_nectary_HS_2_LB |
| INRAE unpublished | ANN1430_nectary_WS_2_LB |
| INRAE unpublished | ANN1430_ovary_CT_2_LB |
| INRAE unpublished | ANN1430_ovary_HS_2_LB |
| INRAE unpublished | ANN1430_ovary_WS_1_LB |
| INRAE unpublished | ANN1430_pistil_CT_1-b_LB |
| INRAE unpublished | ANN1430_pistil_HS_1-b_LB |
| INRAE unpublished | ANN1430_pistil_WS_1_LB |
| INRAE unpublished | ANN1438_anthere_CT_1_LB |
| INRAE unpublished | ANN1438_anthere_HS_1_LB |
| INRAE unpublished | ANN1438_nectary_CT_1_LB |
| INRAE unpublished | ANN1438_nectary_HS_1_LB |
| INRAE unpublished | ANN1438_pistil_CT_2_LB |
| INRAE unpublished | ANN1438_pistil_HS_1-b_LB |
| INRAE unpublished | ANN1438_pistil_WS_1-b_LB |
| INRAE unpublished | ANN1510_leaf_CT_2_LB |

| | |
| --- | --- |
| INRAE unpublished | ANN1510_leaf_HS_2_LB |
| INRAE unpublished | ANN1510_leaf_WS_2_LB |
| INRAE unpublished | ANN1510_ovary_CT_3_LB |
| INRAE unpublished | ANN1510_ovary_HS_1_LB |
| INRAE unpublished | ANN1510_ovary_WS_1_LB |

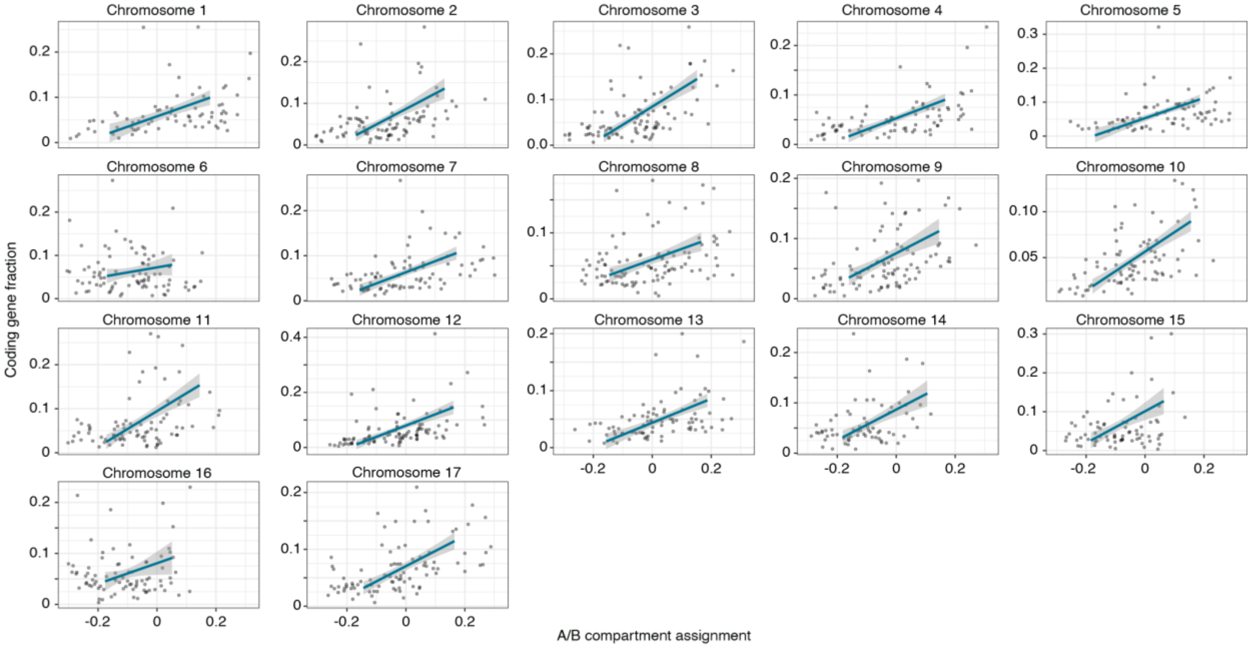


**Fig. S1: Correlation between abundance of genes and A/B compartments in sunflower chromosomes.** Positive values of A/B compartment assignment correspond to A compartments.

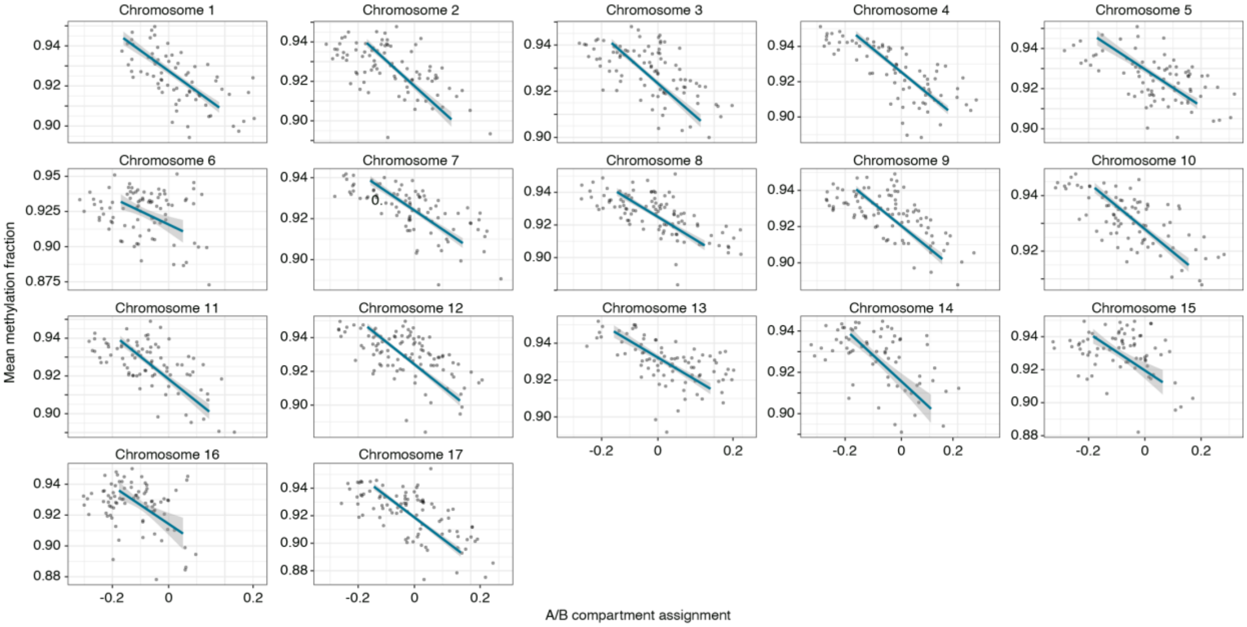


**Fig. S2: Correlation between methylation levels and A/B compartments in sunflower chromosomes.** Positive values of A/B compartment assignment correspond to A compartments.

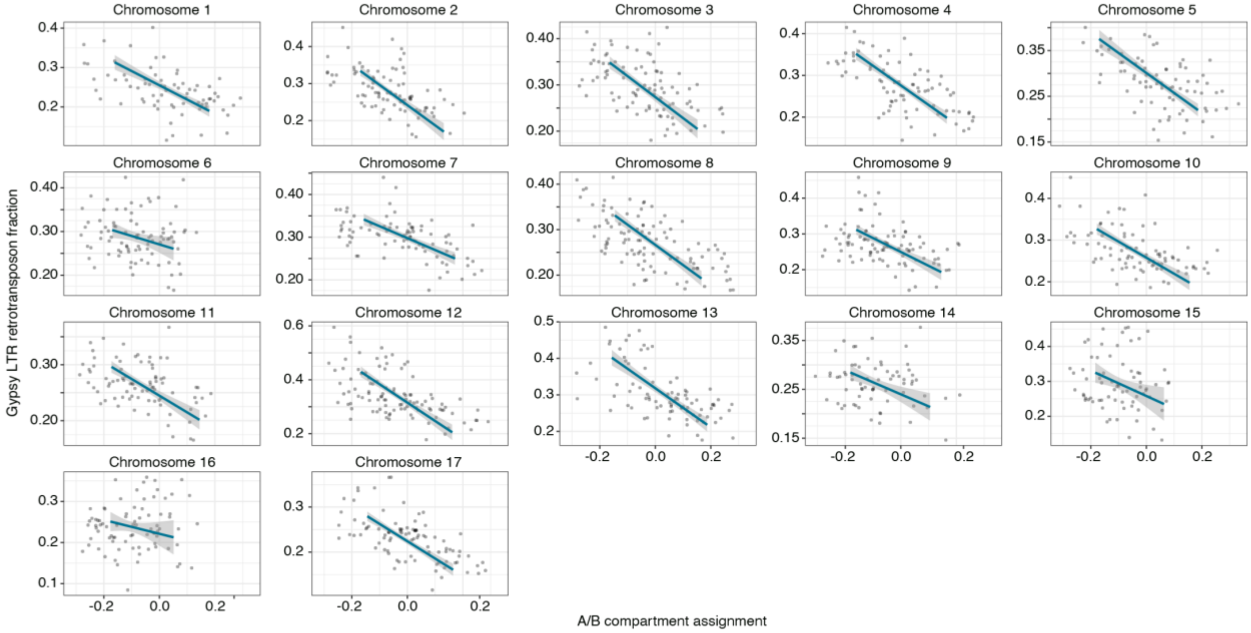


**Fig. S3: Correlation between abundance of Gypsy LTR transposons and A/B compartments in sunflower chromosomes.** Positive values of A/B compartment assignment correspond to A compartments.

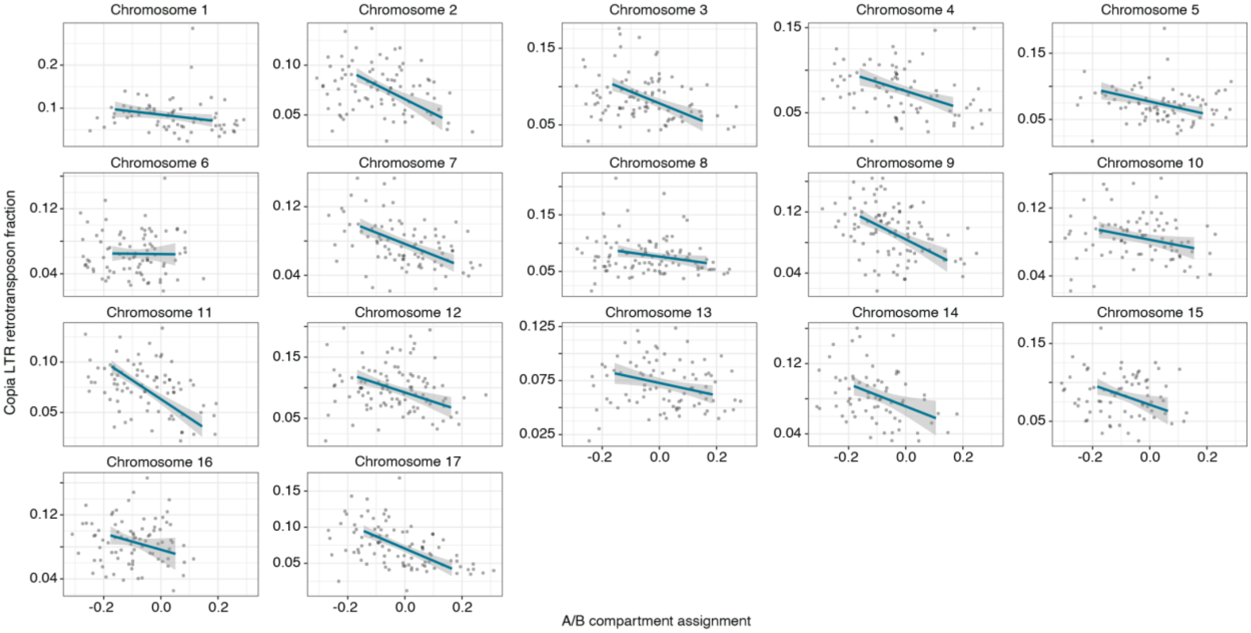


**Fig. S4: Correlation between abundance of Copia LTR transposons and A/B compartments in sunflower chromosomes.** Positive values of A/B compartment assignment correspond to A compartments.

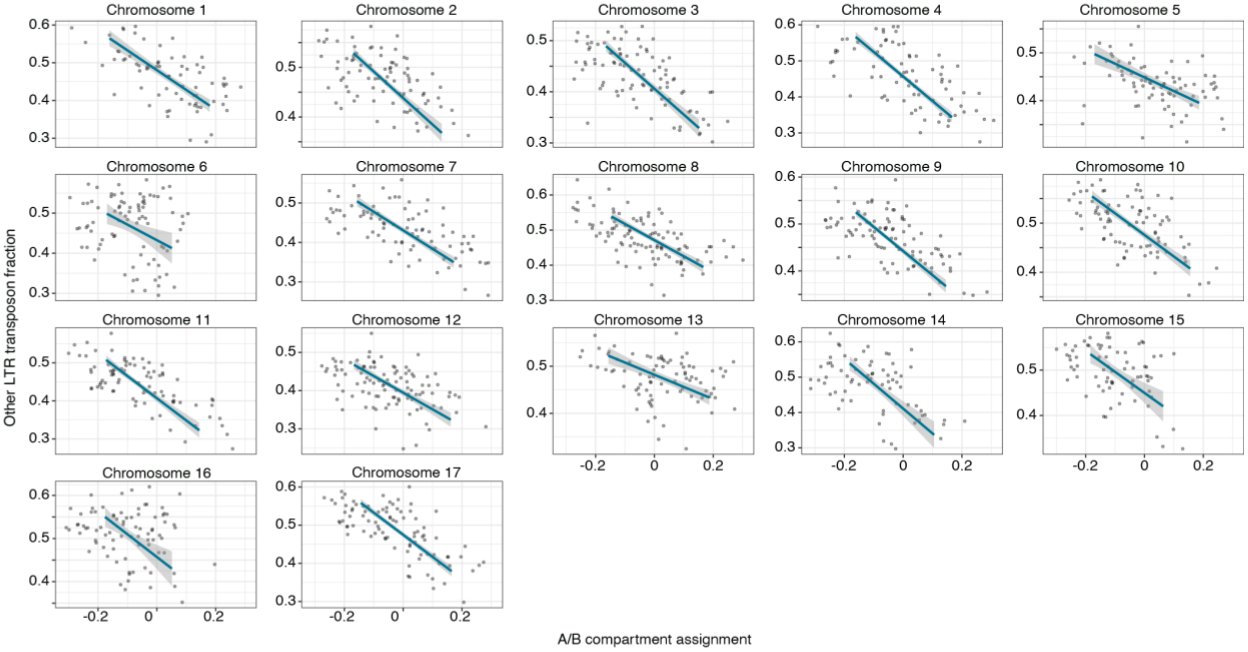


**Fig. S5: Correlation between abundance of other (not Copia or Gypsy) LTR transposons and A/B compartments in sunflower chromosomes.** Positive values of A/B compartment assignment correspond to A compartments.
